# Antifungal interaction profiling in 114 *Candidozyma auris* isolates reveals conserved directional effects and consistent fluconazole with amphotericin B antagonism

**DOI:** 10.64898/2026.11.30.770156

**Authors:** Emma Vikdahl, Eleni Karaiskou, Jayoung Kim, Gi-Ho Sung, Yun Woo Lee, Yong Kyun Kim, Dan I. Andersson, Nikos Fatsis-Kavalopoulos

## Abstract

**Background:** *Candidozyma auris* is a WHO critical-priority fungal pathogen in which extensive antifungal resistance has made echinocandins first-line therapy. Combination therapy has been proposed, but the evidence rests on small panels reporting inconsistent synergy rates, and the fractional inhibitory concentration index (FICi) cannot identify which drug of a pair drives the outcome.

**Methods:** We tested 114 clinical *C. auris* isolates collected in the Republic of Korea, 2017– 2023, for pairwise interactions between fluconazole, amphotericin B, and anidulafungin, using an agar-gradient assay with three biological replicates per isolate. FICi below 1 was taken as synergistic and above 1 as antagonistic. Each interaction was also resolved into two directional components quantifying each drug’s effect on its partner.

**Findings:** Fluconazole with amphotericin B was antagonistic in 105 (92·1%) of 114 isolates (median FICi 2·77, IQR 1·74–3·59), whereas anidulafungin-containing combinations were centred near additivity (fluconazole 1·21, 0·89–1·92; amphotericin B 1·03, 0·69–1·43). Isolate values formed continuous, unimodal distributions. Anidulafungin promoted amphotericin B in 103 (90·4%) isolates (median directional FIC 0·13); the converse occurred in none. In 47 antagonistic amphotericin B plus anidulafungin isolates, promotion of amphotericin B was unchanged (p=0·20) and antagonism was attributable to amphotericin B detracting from anidulafungin (1·15 vs 0·54, p<0·0001). Amphotericin B detracted from fluconazole in 108 (94·7%) isolates, accounting for antagonism in 102 of 105. Fluconazole with anidulafungin showed no conserved direction.

**Interpretation:** Each combination has a reproducible species-level interaction phenotype, better described by its distribution than by a synergy rate, and resolving interactions by direction identifies which drug drives the outcome. The fluconazole–amphotericin B antagonism is inconsistent with ergosterol depletion. A population centre does not locate an individual isolate, so case-by-case testing retains value.

**Funding:** Funding was provided to DIA by the Swedish Research Council (2024-060979 and to NFK by Eurostars ASEND-MDR as well as the Åke Wibergs foundation (M25-0091).

## Introduction

Fungal pathogens are of growing clinical concern, and the World Health Organization has placed *Cryptococcus neoformans, Aspergillus fumigatus* and *Candidozyma auris* (formerly *Candida auris*; hereafter *C. auris*) among its highest-priority fungal pathogens (1,2). Since its first description in 2009, *C. auris* has spread rapidly worldwide, and the number of reported cases has increased every year since surveillance began (3). Its success as a nosocomial pathogen is attributed to persistent colonization of multiple skin sites, robust biofilm formation, tolerance to many commonly used disinfectants, and antifungal resistance, which together enable efficient transmission between hospitalized patients (4,5). The extensive antifungal resistance has made echinocandins the recommended first-line treatment (6). In a multicontinental genomic and epidemiological study, 93% of isolates were resistant to fluconazole, whereas resistance to amphotericin B and to echinocandins was less frequent (7). Isolates resistant to all three major antifungal classes are nevertheless increasingly reported, and pan-resistant cases have now been documented in several parts of the world (8–12).

For pathogens with high levels of resistance and few treatment options, combination therapy is generally considered a sound strategy (13,14). Beyond the potential for synergistic activity, combining drugs that act on different cellular targets may slow the emergence of resistance and may permit lower doses with correspondingly reduced toxicity, both of which are relevant for *C. auris*, whose infections typically occur in patients with substantial comorbidities (15). The clinical evidence for the benefit of combinations nevertheless remains limited. Current guidelines recommend combination therapy only for selected manifestations of candidiasis, such as endocarditis and central nervous system infection (6), and for *C. auris* no clinical trial of combination therapy has been reported to date (16). Studies in vitro have produced inconsistent synergy frequencies, and one likely contributor is the isolate itself, since antimicrobial interactions vary between isolates of the same species, as has been documented for antibiotic combinations in various Gram-negative bacteria and for antifungal combinations in *C. albicans* (17–19).

The way an interaction is summarized also determines what can be learned from it. The fractional inhibitory concentration index (FICi) condenses the interaction strength of a drug pair into a single value and answers only whether the pair as a whole is synergistic, additive or antagonistic. Treatment of *C. auris* rarely begins from a free choice between two agents, since an echinocandin is already established as first-line therapy, so the clinically relevant question is whether adding a second drug strengthens or weakens the activity of the primary agent. Answering this requires the interaction to be resolved by direction, because the effect of one drug on its partner need not be reciprocal: one agent may promote the activity of its partner while that partner detracts from its own, and a single index reports only the net result (20). In this study, we profiled the pairwise interactions of fluconazole (FLC), amphotericin B (AMB) and anidulafungin (ANI) against clinical *C. auris* isolates collected in the Republic of Korea. We used the previously established CombiANT method for antifungal interaction screening of 114 isolates (17), making this the largest study reported to date. For each combination we determined the overall FICi and resolved the interaction into its two directional components, quantifying the extent to which each drug promoted or detracted from the activity of the other.

## Results

We tested 114 *C. auris* isolates for their interaction profiles towards three antifungals, using the previously described and validated CombiANT method (17–19,21). The three combinations differed clearly in their overall interaction profiles (Friedman test, p < 0·001), and all three differed from each other in pairwise comparisons (Wilcoxon signed-rank test, p < 0·001). FLC and AMB gave the highest FICi values, with a median of 2·77 (IQR 1·74 to 3·59), and 92·1% (105/114) of isolates were classified as antagonistic. The combinations containing ANI were centred close to additivity, with median FICi values of 1·21 (IQR 0·89 to 1·92) for FLC and ANI and 1·03 (IQR 0·69 to 1·43) for AMB and ANI (figure 1). Applying the conventional checkerboard cutoffs to the same data, 17·5% (20/114) of isolates had an FICi above 4 for FLC and AMB, compared with a single isolate for each of the ANI combinations, whereas FICi values of 0·5 or below were seen in 7·9% (9/114) of isolates for AMB and ANI, 2·6% (3/114) for FLC and ANI and 0·9% (1/114) for FLC and AMB.

**Figure 1.**
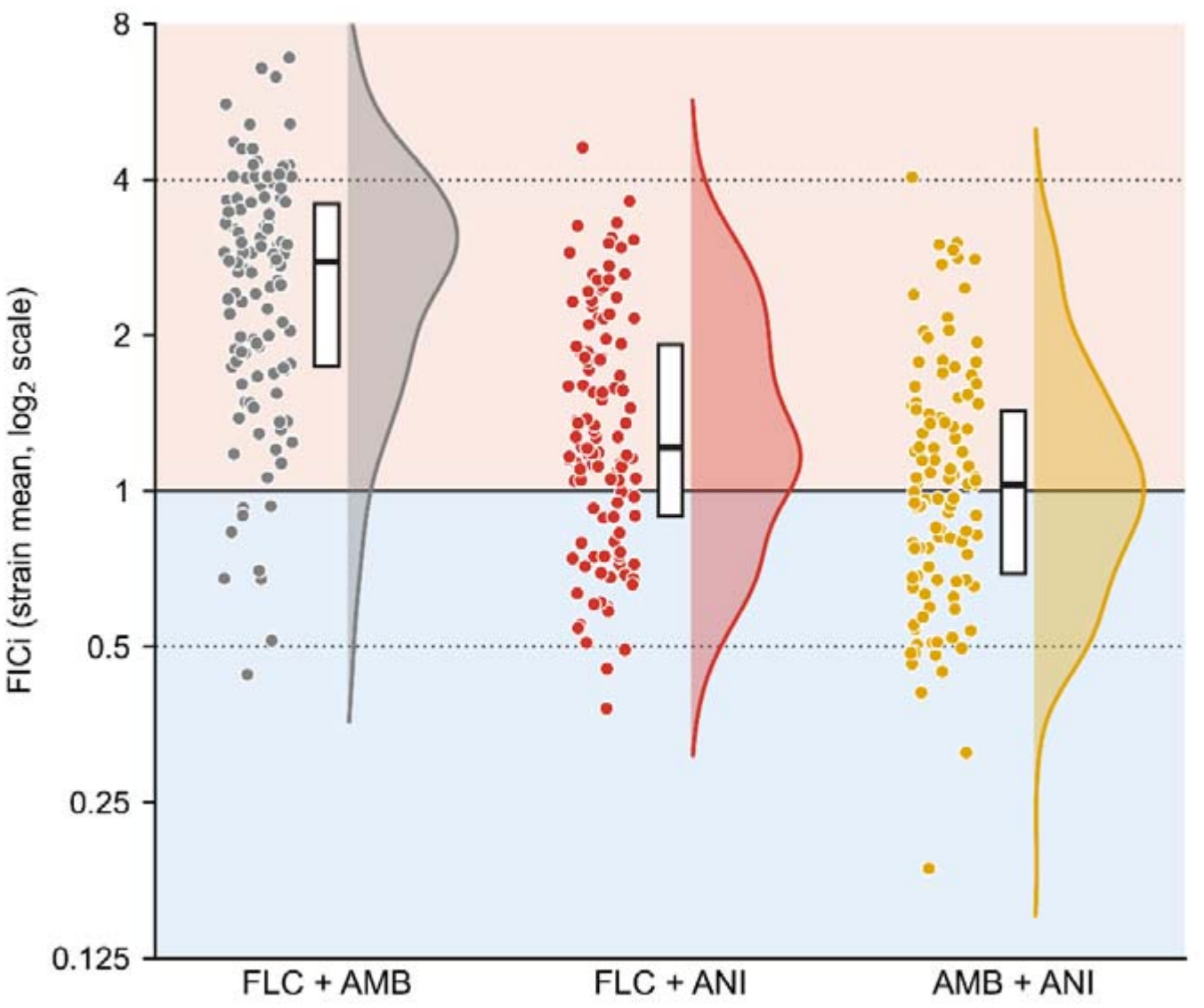
Interaction profiles of fluconazole, amphotericin B and anidulafungin combinations in 114 *C. auris* clinical isolates. Fractional inhibitory concentration indices (FICi) for fluconazole + amphotericin B (FLC + AMB), fluconazole + anidulafungin (FLC + ANI) and amphotericin B + anidulafungin (AMB + ANI), measured with the CombiANT method. Each point represents one isolate and shows the mean FICi of three biological replicates. Each half-violin shows the distribution of isolate means as a kernel density estimate. Each box shows the median and interquartile range. FICi is plotted on a log[ scale. The solid line marks additivity (FICi = 1). Values below it (blue background) were classified as synergistic and values above it (red background) as antagonistic. Dotted lines mark the conventional checkerboard cutoffs for synergy (FICi ≤ 0·5) and antagonism, shown for reference only. Synergy was observed in 9/114 (7·9%) isolates for FLC + AMB, 34/114 (29·8%) for FLC + ANI and 56/114 (49·1%) for AMB + ANI.

Because the boundary between synergy and antagonism lies at an FICi of 1, isolates close to it are assigned to one class or the other on very small differences. Within a near-additive band of 0·9 to 1·1 we found 2·6% (3/114) of isolates for FLC and AMB, 10·5% (12/114) for FLC and ANI and 19·3% (22/114) for AMB and ANI. For AMB and ANI the population median of 1·03 lies inside this band, so the almost even division of this combination between synergy (49·1%, 56/114) and antagonism (50·9%, 58/114) reflects a distribution centred on additivity rather than a separation of the cohort into two distinct groups.

The distribution of isolate values around these medians was continuous and unimodal for all three combinations. On a log[ scale the isolate means were consistent with a log-normal distribution for FLC and ANI (skew +0·03; Shapiro-Wilk W = 0·987, p = 0·35) and for AMB and ANI (skew +0·03; W = 0·991, p = 0·62), whereas that for FLC and AMB was mildly skewed towards lower values (skew −0·77; W = 0·957, p = 0·001). The central 90% of isolates spanned a comparable range in all three combinations, 5·6-fold for FLC and AMB (5th to 95th percentile 0·87 to 4·86), 5·3-fold for FLC and ANI (0·57 to 3·03) and 5·7-fold for AMB and ANI (0·48 to 2·77). Each combination therefore describes a single continuous interaction phenotype across the cohort rather than a set of discrete isolate categories.

Summary statistics that depend on classifying each isolate individually were correspondingly uninformative, with synergy in at least one of the three combinations seen in 57·9% (66/114) of isolates, synergy in all three in 1·8% (2/114) and antagonism in all three in 42·1% (48/114). FICi values were nevertheless correlated between combinations, clearest between the two containing ANI (Spearman’s ρ = 0·41, p < 0·001, on isolate means), but weaker between FLC with AMB and FLC with ANI (ρ = 0·24, p = 0·009), and not detectable between FLC with AMB and AMB with ANI (ρ = 0·07, p = 0·43).

Resolving each interaction into its two directional components showed that the three combinations differ in how consistently a given direction of effect recurs across the cohort (figure 2). The most consistent effect was the promotion of AMB by ANI. ANI promoted the action of AMB in 90·4% (103/114) of isolates, with a median FIC of 0·13 (IQR 0·06 to 0·28), and in 43 of these the value lay at the lower detection limit of the assay. The effect of AMB on ANI was weaker and predominantly detracting (78·1%, 89/114; median FIC 0·87). The reverse unilateral pattern, in which AMB promoted ANI while ANI detracted from AMB, was not observed in any isolate (figure 2C).

**Figure 2.**
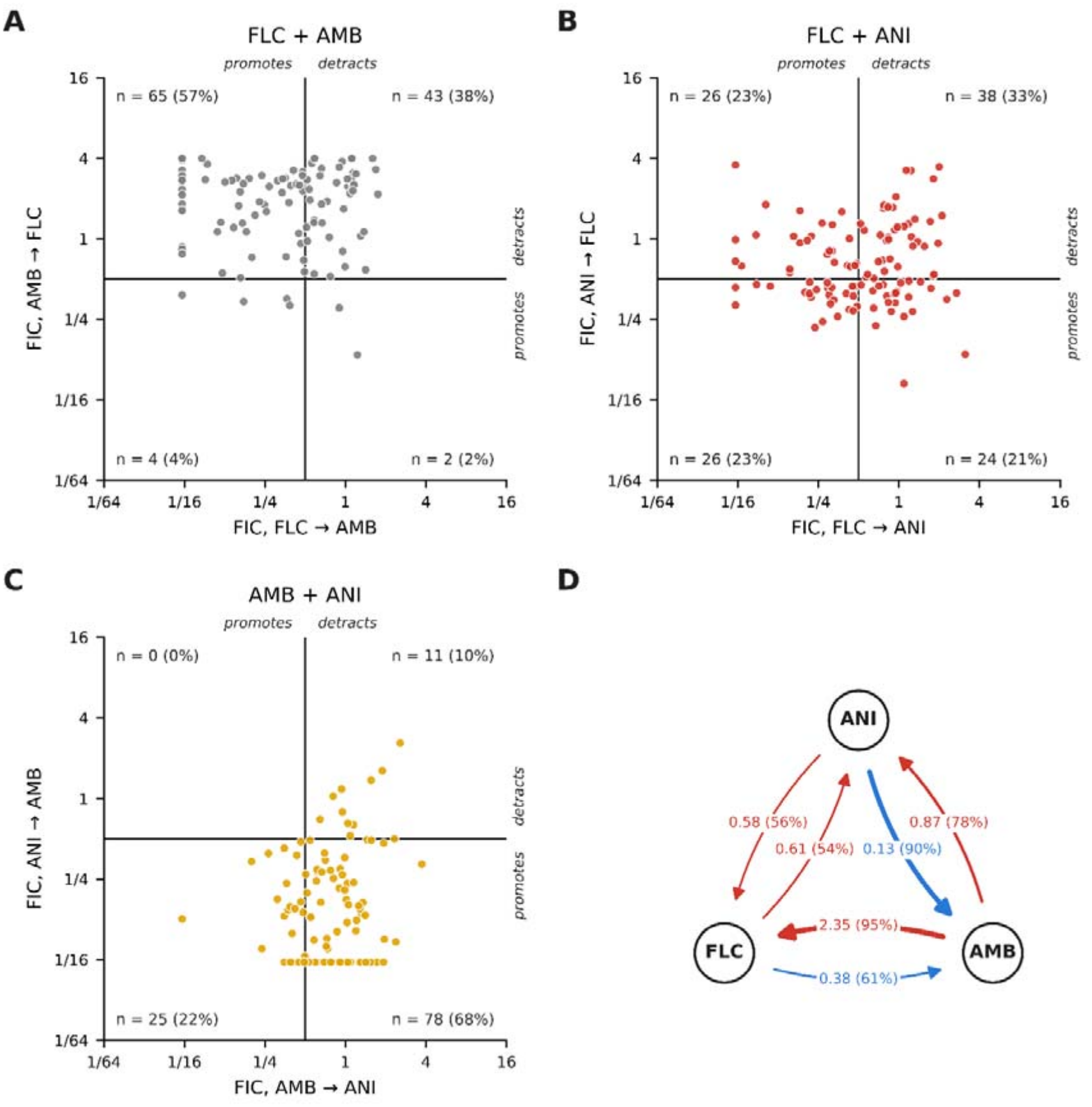
Directional interactions between fluconazole, amphotericin B and anidulafungin in 114 *C. auris* clinical isolates. (A–C) Interaction maps for (A) fluconazole + amphotericin B (FLC + AMB), (B) fluconazole + anidulafungin (FLC + ANI) and (C) amphotericin B + anidulafungin (AMB + ANI). Directional FIC values were derived from the CombiANT method as described in the Methods (20). Each point is one isolate and shows the mean directional FIC of three biological replicates. The x-axis shows the effect of the first drug on the second, and the y-axis shows the reverse. FIC values below 0·5 indicate that a drug promotes the action of its partner, and values above 0·5 indicate that it detracts from it. The lines at FIC = 0·5 divide each map into four groups: both drugs promote each other (lower left), both detract from each other (upper right), or one drug promotes its partner while the partner detracts from it (upper left and lower right). The number and percentage of isolates in each group are shown in the corners. Both axes are on a log[ scale. Points along FIC ≈ 0·06 are at the lower detection limit of the assay. (D) Summary of the median directional effect for all six drug–drug directions. Each arrow points from the acting drug to the affected drug. Blue arrows show promotion and red arrows show detraction, based on the median FIC across isolates. Arrow width scales with the size of the median effect relative to 0·5. Labels give the median FIC and, in brackets, the percentage of isolates showing the same direction of effect.

Promotion of AMB by ANI was present in all 56 isolates with a synergistic FICi and in 47 of the 58 isolates classified as antagonistic. These 47 isolates allow the origin of the unfavourable index to be identified directly. The promoting effect of ANI on AMB in this subgroup was indistinguishable from that in the synergistic isolates (median FIC 0·13, IQR 0·06 to 0·24, against 0·08, IQR 0·06 to 0·17; p = 0·20), whereas the detracting effect of AMB on ANI was considerably stronger (median FIC 1·15, IQR 0·99 to 1·43, against 0·54, IQR 0·42 to 0·72; p < 0·001), and AMB detracted from ANI in all 47 of them. The antagonistic index of this combination in half of the cohort therefore does not arise from a failure of ANI to promote AMB, but from the opposing effect of AMB on ANI.

The detraction of FLC by AMB was similarly consistent. AMB detracted from the action of FLC in 94·7% (108/114) of isolates, with a median FIC of 2·35 (IQR 1·21 to 2·86), and reached the upper limit of the assay in 11 isolates. In the opposite direction FLC promoted the action of AMB in 60·5% (69/114) of isolates, with a median FIC of 0·38 and 25 isolates at the lower limit (figure 2A). Among the 105 isolates with an antagonistic FICi, AMB detracted from FLC in 102, indicating that the overall antagonism of this combination is attributable mainly to the effect of AMB on FLC.

The combination of FLC and ANI showed no comparable consistency in either direction. Median FIC values lay close to the 0·5 threshold in both directions, at 0·61 for the effect of FLC on ANI and 0·58 for the effect of ANI on FLC, and isolates were distributed across all four interaction types in nearly equal proportions (figure 2B, 2D). Of the 34 isolates with a synergistic FICi, 26 showed promotion in both directions. At the level of the population this combination therefore has no conserved directional asymmetry, in contrast to the other two, and the spread of outcomes around additivity is correspondingly wide.

Directional FIC values are bounded by the concentration range of the assay, and 43 isolates reached the lower limit for the effect of ANI on AMB, 25 the lower limit for the effect of FLC on AMB and 11 the upper limit for the effect of AMB on FLC. Because such values are at the limit of detection, the medians above understate the corresponding effects, and we therefore characterized these effects primarily by the proportion of isolates showing each direction of effect.

## Discussion

Single-drug susceptibility became interpretable once it was described as a population rather than as a set of individual results, since it is the wild-type distribution of a species that defines what counts as unusual and from which epidemiological cutoffs are derived. Combination testing has had no equivalent, because a panel of a few dozen isolates yields a synergy rate but not a distribution. Across 114 isolates each of the three combinations produced a single continuous, unimodal distribution, log-normal in two of the three, with the central 90% of isolates spanning between five and six fold. Each combination therefore has a characteristic interaction phenotype in *C. auris*, defined by a centre and a spread rather than by the proportion of isolates falling on one side of a threshold. This is the level at which a wild-type interaction phenotype could be defined for the species, and the level at which interaction testing could be made comparable between laboratories and over time.

A population phenotype locates the centre of a distribution, not the position of any one isolate within it. For AMB with ANI that centre falls inside the near-additive band, with the central 90% of isolates spread over nearly six fold and the cohort divided almost evenly between synergy and antagonism, so the species-level value cannot indicate on which side of additivity a given isolate will fall. Because the three combinations were at best weakly correlated, testing one pair does not substitute for another either, and there is therefore a practical case for measuring the specific combination against the specific isolate rather than relying on a species-level expectation.

The interaction index itself discards the information needed to explain any mechanistic result. Because it combines the contributions of both drugs, an unfavourable value cannot distinguish a combination in which neither drug assists the other from one in which a strong promotive effect is cancelled by a stronger opposing effect. Resolving the interaction by direction recovers that distinction, and it makes the data mechanistically testable, because mechanisms predict directions.

For AMB and ANI the directional data agree with the expected mechanism. The two drugs act on different cellular structures, AMB binding ergosterol in the plasma membrane and ANI inhibiting the synthesis of β-(1,3)-D-glucan in the cell wall (22). Compromising the cell wall is expected to improve the access of AMB to its membrane target, which predicts a specific asymmetry: ANI should promote the activity of AMB, whereas AMB should do comparatively little for ANI. This is what we observed, and the reverse unilateral pattern did not occur in a single isolate. Synergy between AMB and echinocandins has been reported before at rates ranging from 12% of isolates to all five isolates tested (17,23). The directional analysis indicates that the promotive effect underlying those reports is close to universal in this species, and that it is the second direction which determines whether the combination is scored as synergistic. In the antagonistic isolates in which ANI still promoted AMB, that promotion was undiminished and the unfavourable index arose entirely from the opposing effect of AMB on ANI, whose basis remains to be established. A single index would have recorded these isolates as antagonistic, and the promotive effect would have passed unnoticed.

For FLC and AMB the directional data run counter to the expected mechanism in both directions. The conventional explanation for azole and polyene antagonism is that inhibition of ergosterol biosynthesis by the azole depletes the membrane of the sterol that the polyene binds, which predicts that FLC should detract from the action of AMB (22). We observed the opposite, with FLC promoting AMB in a majority of the isolates. The prediction fails in the other direction as well, since permeabilization of the membrane by AMB might be expected to increase the intracellular access of FLC and so to promote it, whereas AMB detracted from FLC in almost every isolate and accounted for the antagonism in nearly all of those classified as antagonistic. Antagonism between these two classes has been reported previously in *C. albicans*, which indicates that the effect is not confined to *C. auris* (17), but the direction in which we observe it shows that ergosterol depletion alone does not explain it. Establishing what does account for it will require measurements of membrane sterol content and of drug uptake.

For FLC and ANI there is no conserved direction to explain. Median directional FIC values lay close to the threshold separating promotion from detraction in both directions, and isolates were distributed across all four interaction types. Combinations of azoles with echinocandins have been examined repeatedly against *C. auris* and reported as synergistic at appreciable rates (12,24–26), and our cohort agrees with those reports in showing that favourable outcomes occur. What it adds is that no single directional relationship predominates across the species, although where a favourable outcome does arise it tends to involve reciprocal rather than one-sided enhancement.

These directional patterns bear on a question the summary index cannot address. Treatment of invasive *C. auris* infection begins from an echinocandin, so the practical question is not which pair performs best in the abstract, but what happens to the activity of the echinocandin, and to that of the drug placed alongside it, once the two are combined. Read in that way our data separate the three combinations clearly. Adding AMB to an echinocandin acts principally on AMB rather than on the echinocandin. Adding FLC to an echinocandin produces no consistent effect in either direction. Adding AMB to FLC, were FLC the primary agent, would be expected to reduce its activity in almost every isolate. Importantly, these are statements about drug activity measured *in vitro* and not treatment recommendations. The relationship between a laboratory interaction and the outcome in a patient remains to be established for this pathogen, and for the one combination in which the two have been compared in a related species the behaviour *in vivo* was more favourable than that *in vitro*, possibly for pharmacokinetic reasons (27).

The proportion of isolates reported as synergistic or antagonistic depends strongly on where the boundaries are placed, and this accounts for much of the apparent disagreement between studies. Under the conventional checkerboard convention, synergy requires an index of 0.5 or below and antagonism an index above 4 (28), and the interval between those values absorbs most isolates irrespective of how they behave. The same arithmetic explains why our synergy rates for azole and echinocandin combinations are lower than the 40% (25) and up to 60% (26) previously reported for anidulafungin with voriconazole, so that the comparison is one between classification schemes rather than between biological findings. Which value of the index corresponds to a difference in treatment outcome remains unknown, and establishing that correspondence would do more to make interaction testing interpretable than any further refinement of the thresholds.

Our study also has several limitations. It provides no *in vivo* data, and the interactions we measure may not translate into improved outcomes in infections where host factors and immune function contribute. The cohort is also likely to be homogeneous with respect to clade. Clade I has been reported in Korea (29), but clade II predominates among Korean isolates (30). Clade II is recovered mainly from the external ear, causes comparatively few invasive infections and is generally less resistant than the other clades (3). Extending the testing across as many clades as possible would show whether the distributions described here are maintained. Finally, all three pairwise interactions are read from a single plate, so a reading error affecting one drug gradient can influence two of the three indices at once, and the correlations between combinations should be interpreted with that shared source of variation in mind.

The most informative next step is to establish what the directional effects described here correspond to in a treated infection. For AMB with ANI this is a well-posed question, because the promotive direction is nearly invariant across the species while the opposing direction varies. Thus, future prospective clinical studies could test whether the net effect follows the summary index or the promotive component alone. Beyond the three combinations examined here, resolving interactions by direction offers a way to describe interaction phenotypes for a species rather than for a panel, and to identify, for any given primary agent, which companion drugs enhance its activity and which oppose it.

## Materials and methods

*C. auris* isolates (n=114) collected between 2017 and 2023 were included in the study, provided by the Fungi Specialized Pathogen Resource Bank under the National Culture Collection for Pathogens (NCCP). The main collection site was ear, followed by urine, abscess, blood and wound. Anidulafungin, amphotericin B and fluconazole were purchased from Sigma-Aldrich, dissolved in DMSO and stored in single-use aliquots at −20 °C. Yeast extract peptone dextrose (YPD) media and agar were used for all experiments. The original collection of these isolates was approved by the Institutional Review Board of International St. Mary’s Hospital (IRB No. IS16EISI0043).

Interaction screening was done using CombiANT (RxDynamics) with an adapted protocol for yeast (17); plate preparation and inoculation are described in the appendix. Plates were incubated at 37 °C for 24 to 48 h until confluent growth could be observed, and analysis was done using the provided software (RxDynamics). FICi values below 1 were considered synergistic, values above 1 antagonistic and values equal to 1 additive(20). Directional effects of the combinations were obtained from the separate FIC values returned by the CombiANT analysis (20).

## Statistical analysis

All analyses were performed in Python 3 using the pandas, NumPy and SciPy libraries, on the mean of the three biological replicates of each isolate. The three combinations were compared using the Friedman test and pairwise Wilcoxon signed-rank tests with Holm adjustment.

Distribution shape was assessed by the sample skewness and the Shapiro-Wilk test on log□-transformed isolate means, associations between combinations were quantified by Spearman rank correlation, and subgroups were compared using the Mann-Whitney U test. All tests were two-sided. Full definitions of the classification thresholds, the variance partition and the treatment of values at the limits of the assay are given in the appendix, together with a script that reproduces every statistical result reported here from the primary data.

